# Tumor-Immune cross talk in CLL: Tunneling nanotubes facilitate mitochondrial transfer and are modulated by CAR design

**DOI:** 10.64898/2026.11.27.769676

**Authors:** Narendra Varma Gottumukkala, Michal Šmída

## Abstract

Chronic lymphocytic leukemia (CLL) is characterized by severe T-cell exhaustion, limiting the efficacy of autologous T cells and chimeric antigen receptor (CAR) T-cell therapies. While soluble factors are known contributors, direct intercellular physical interactions remain poorly understood. Using patient samples and in vitro models (HG3, MEC1), we demonstrate that CLL cells actively obtain mitochondria from T cells and CAR T cells. Using pharmacological inhibitors, we confirm this transfer is strictly dependent on actin-driven tunneling nanotubes (TNTs), which are sensitive to Cytochalasin B, rather than exosomes, which are insensitive to GW4869. Clinically, this mitochondrial depletion correlates with elevated exhaustion markers in patient T cells. Crucially, we reveal that the susceptibility of CAR T cells to TNT-mediated mitochondrial loss is influenced by their costimulatory architecture, with 4-1BB exhibiting distinct vulnerability compared to CD28. TNT-mediated mitochondrial transfer represents a novel mechanism of immune evasion in CLL. Disrupting this physical transfer by either pharmacologically or through optimized CAR costimulatory engineering will presents a critical new strategy for overcoming immune exhaustion in CLL.

## INTRODUCTION

Chronic lymphocytic leukemia (CLL) is accompanied by T-cell abnormalities that include defective immunological synapse formation, impaired cytotoxicity, and increased inhibitory-receptor expression^1–3^. These defects are heterogeneous and do not uniformly entail loss of cytokine production^2^. Mitochondrial dysfunction across CLL T-cell subsets provides an additional metabolic dimension to immune impairment; ex vivo metabolic reprogramming can improve chimeric antigen receptor (CAR) T-cell persistence and antileukemic activity in an immunocompetent CLL model^4^. Understanding how leukemic cells influence T-cell mitochondrial fitness is therefore relevant to both endogenous antitumor responses and engineered T-cell therapies.

Intercellular organelle exchange offers a potential mechanism linking malignant cells to immune-cell metabolic fitness. Tunneling nanotubes (TNTs) are actin-containing intercellular connections capable of transporting vesicles and organelles^4^. In cancer models, malignant cells can acquire mitochondria from immune cells through nanotubes, increasing cancer-cell metabolic activity while depleting immune-cell mitochondrial resources^5^. Conversely, stromal-cell mitochondrial donation to CD8^+^ T cells enhances respiratory capacity and antitumor activity in preclinical models^6^. These contrasting findings indicate that the consequences of mitochondrial transfer depend on the donor–recipient context, rather than transfer being uniformly beneficial or detrimental.

CAR costimulation may further shape this interaction. CD28-containing CARs favor glycolytic, effector-associated programs, whereas 4-1BB-containing CARs promote mitochondrial biogenesis, respiratory capacity, and memory-associated differentiation^7^. Complementary studies of 4-1BB stimulation demonstrate enhanced T-cell mitochondrial capacity^8^. How these metabolic differences relate to mitochondrial exchange with CLL cells remains incompletely defined. Here, we investigate mitochondrial acquisition between CLL cells and conventional or CAR T cells, its directionality and contact/actin dependence, and its relationship to CAR costimulatory architecture. We further examine recipient-cell bioenergetics and subsequent CAR T-cell function under conditions that reduce transfer.

## METHODS

HG3 and MEC1 CLL lines were transduced to stably express Azurite. Primary T cells were activated with anti-CD3/CD28 beads for 24h, transduced with mito-DsRed lentivirus and with CD19-41BB-CAR or CD19-CD28-CAR. They were mixed with CLL lines or primary CLL cells at 2:1 T-to-CLL ratio and mitochondrial transfer was quantified as percentage of viable Azurite+ CLL cells positive for mito-DsRed. Co-cultures were treated with 1uM GW4869 or Cytochalasin B, where indicated. Co-cultures were evaluated by flow cytometry and relevant cells eventually sorted. Production of ATP, H_2_O_2_ or IL-2 were assessed in sorted cells by relevant assays according to the manufacturer’s instructions. Zeiss ELYRA super-resolution microscope was used to image TNTs, F-actin, tubulin and mitochondria upon staining with specific antibodies, live-cell imaging and time-lapse microscopy visualized TNT formation and mitochondria exchange using SiR-actin and MitoTracker Deep Red.

## RESULTS AND DISCUSSION

Our confocal microscopy of CLL cells revealed tunnel-like structures formed between two (or more) CLL cells that were stained with polymerized F-actin (Figure 1A, 1B and S1). With the help of confocal fluorescence imaging, we identified that these long thin connections are lined with both F-actin and tubulin chains and that they contain mitochondria, thereby resembling recently identified tunneling nanotubes (TNTs) (Figure 1A, 1B). The 3D reconstruction of such nanotube containing mitochondria is available as figure S1C. The same structures were observed in both CLL cell lines HG3 (Figure 1A) and MEC1 (Figure 1B) and in primary CLL samples, where they seemed to be unaffected by the present genetic aberration, e.g. NOTCH1, SF3B1 mutations (Figure 1C) or IGHV-mutated status (Figure S1B). Thus, mitochondria-containing intercellular connections were observed in established CLL models and primary leukemic cells with different molecular backgrounds. We also captured the process of TNT formation and the real-time transfer of mitochondria through these TNTs within CLL model using time-lapse microscopy (Figure S1D-F).

**Figure 1.**
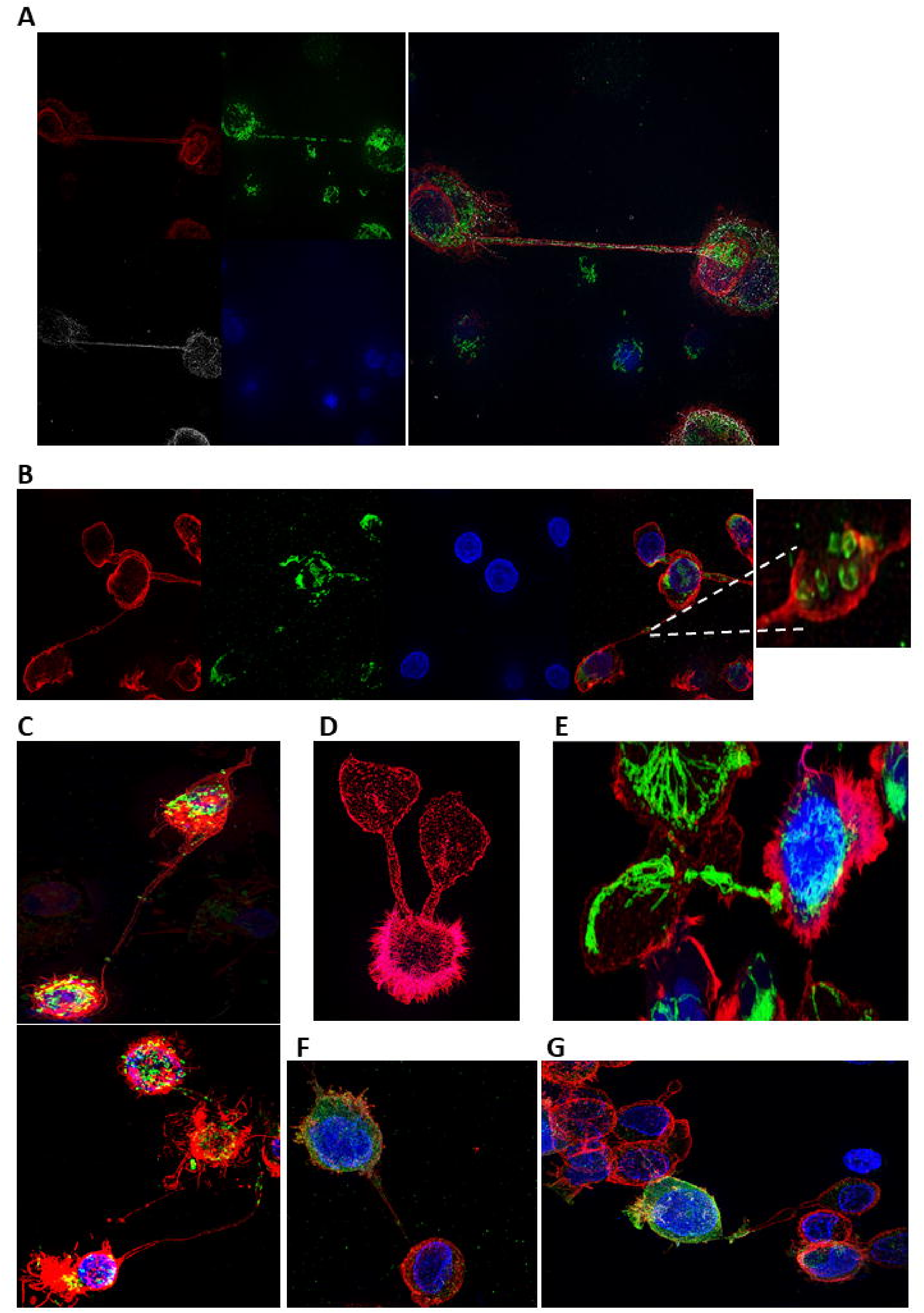
Mitochondria localize along F-actin- and microtubule-containing intercellular bridges in CLL cells. **(A)** Fixed and permeabilized HG3 cells were imaged by Lattice SIM on a Zeiss Elyra super-resolution microscope equipped with a 63× oil-immersion objective. From left to right, split panels show nuclei (DAPI, blue), mitochondria (anti-TOMM20 with Alexa Fluor 488 secondary antibody, green), F-actin (phalloidin rhodamine, red), microtubules (anti-tubulin with Alexa Fluor 647 secondary antibody, white), and the merged overlay. **(B)** Same as A with MEC1 cells. **(C-D)** SF3B1 and NOTCH1 primary CLL cells stained as (A) without tubulin. **(E)** TNT formation between JURKAT T and HG3 azurite cells (left; only F-actin and azurite) Right (F-actin red, HG3 Azurite and Mitochondria Green) **(F)** TNT formation between primary CART(GFP) and HG3 (non GFP) cells. Scale bars, 10um (A-E)

As various tumor cells were recently shown to form TNTs with T cells, we next investigated whether also leukemic CLL cells can directly connect to T cells via TNTs and therethrough can exchange mitochondria. The co-culture experiment analyzed by confocal imaging indeed showed the TNT formation between T cells and CLL cells (Figure 1D, 1E), as well as between CAR-T and CLL cells (Figure 1F, 1G) and we demonstrated mitochondrial transfer along these tunnels.

TNT-mediated transfer can modify the bioenergetic state and function of donor and recipient cells. In cancer, malignant cells can acquire mitochondria from immune cells through nanotubular connections, suggesting a mechanism by which tumors exploit surrounding cells to support their metabolic adaptation^5^. To assess this in CLL, we genetically modified T cells to express fluorescent dsRed protein in their mitochondria and mixed them with unmodified CLL cells. During the time course experiment, we observed accumulating acquisition of T-cell-derived mitochondrial signal in CLL cell compartment over 72 hours by flow cytometry (Figure 2A). To investigate the metabolic changes associated with mitochondrial acquisition, we compared ATP levels in CLL cells (Azurite^+^) that were dsRed^+^ (have obtained donor-derived mitochondrial signal) and dsRed^−^ (no mitochondria obtained) isolated from the same co-cultures with mito-dsRed-expressing primary T cells from different donors. We found consistently higher levels of ATP in CLL cells that have acquired new mitochondria from T cells, as assessed by CellTiterGlo assay (Figure 2B and S2) and by Seahorse real-time ATP rate assay (Figure 2C). Additionally, we also observed that the CLL cells, which acquired the mitochondria, have also higher production of ROS and H_2_O_2_, the products of mitochondrial metabolic machinery (Figure 2D).

**Figure 2.**
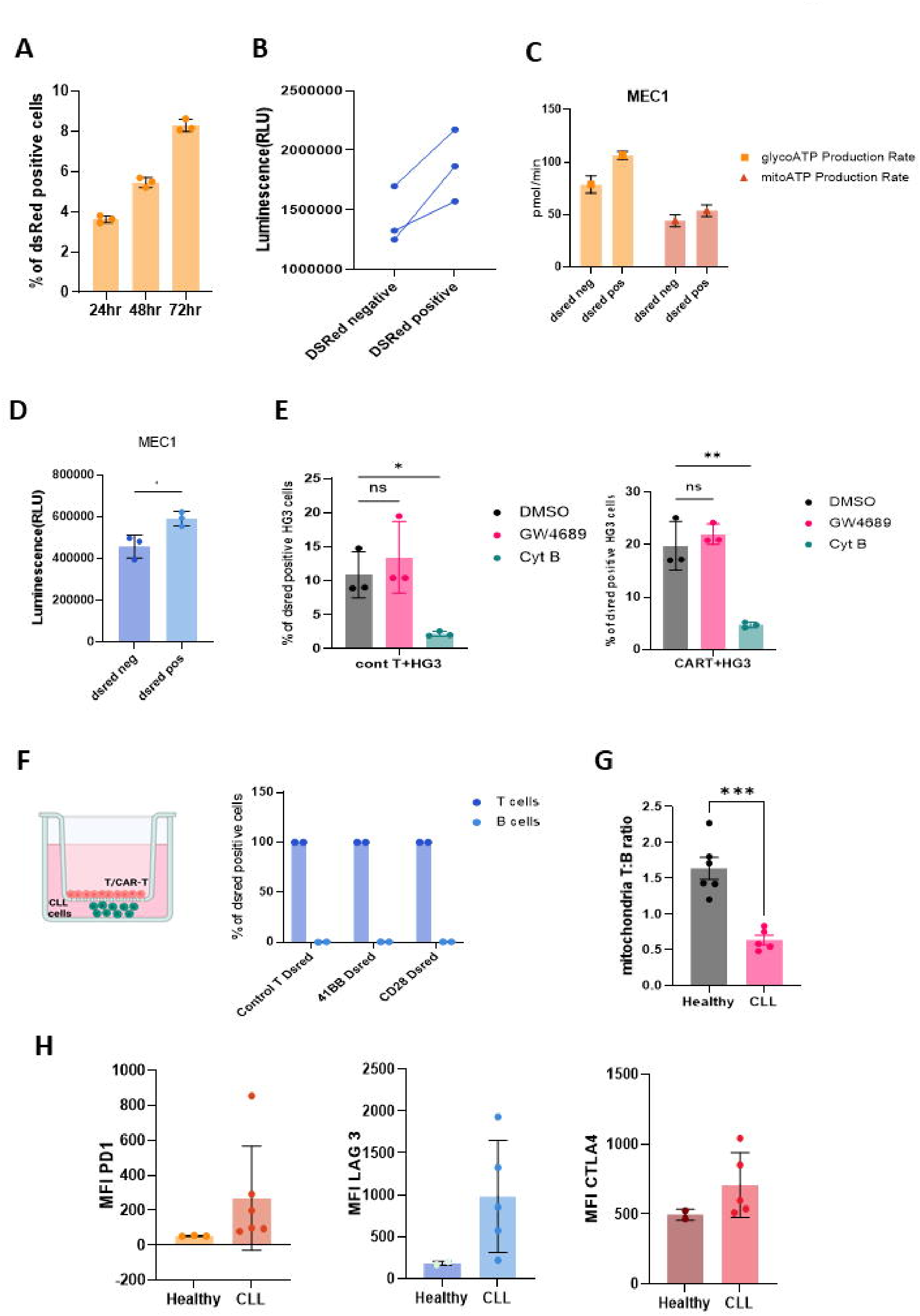
Acquisition of T-cell-derived mitochondrial signal is associated with altered bioenergetics and redox status in leukemic B cells. **(A)** Flow-cytometric quantification of T-cell-derived mito-dsRed signal in leukemic B cells after 24, 48, and 72 hours of coculture with primary T cells expressing mitochondria-targeted dsRed using three different CLL donors and one T cell donor. Cells stained with CD20APC and dsred was quantified from CD20 positive CLL cells from the co-culture. **(B**,**C)** ATP content and ATP production rates in the isolated leukemic-cell populations, assessed by CellTiter-Glo and the Seahorse real-time ATP rate assay, respectively. Equal numbers of sorted dsred^+^ and dsred^-^ cells were used for both the measurements. **(D)** Comparison of ROS and H_2_O_2_ associated readouts between Azurite^+^dsRed^+^ and Azurite^+^dsRed^−^ leukemic cells using promega ROS detection kit. **(E)** Effects of cytochalasin B and GW4869 on the frequency of mito-dsRed acquisition by HG3 cells, measured by flow cytometry relative to vehicle-treated cocultures. DMSO, Exosome inhibitor (GW4869) and cytochalsin B at 1uM were added at the beginning of the co-culture. Mitodsred acquisition after 24hr was measured using flow cytometer, where dsred positive azurite population was gated to quantify the transfer. **(F)** Comparison of mito-dsRed acquisition under direct-contact and transwell-separated coculture conditions, pore size of 0.6micon was used. **(G)** PBMC’s were isolated from the healthy donor and untreated CLL patient cells donors. Cells were incubated with mitotracker deep red and mitochondrial quanity from both the T cells (CD3) and B cells (CD19) were measured using flow cytometry. **(H)** Expression of PD-1, LAG-3, and CTLA-4 on T cells from healthy donors and patients with CLL.

Mitochondria can be exchanged between the cells through either extracellular vesicles, cell fusion or F-actin-containing tunneling nanotubes (TNTs)^4^. To confirm the mode of transfer, we added GW4869 (exosome inhibitor) and cytochalasin B (actin polymerization inhibitor) to the co-cultures. Cytochalasin B treatment markedly reduced mitochondria transfer, leaving a residual frequency below 5%. In contrast, GW4869 treatment did not detectably reduce transfer in both HG3 (Figure 2E) and MEC1 cells (Figure S3). To determine if the transfer is contact-dependent, we physically separated donor and acceptor cells in a trans-well assay, which completely eliminated detectable mitochondrial transfer (Figure 2F). Altogether, this suggests that the transfer of mitochondria is through actin-mediated contact-dependent mechanism and not via exosomes. Importantly, in a reverse experiment, we observed only negligible amount of transfer from CLL cells to T cells, suggesting that the transfer is primarily unidirectional, from T cells into the leukemic cells (Figure S4).

Importantly, T cells from CLL patients exhibit impaired cytotoxic function and increased expression of inhibitory receptors, abnormalities that may contribute to the limited efficacy of autologous T-cell therapies in CLL. Recent evidence further identifies mitochondrial dysfunction across CLL T-cell subsets and links mitochondrial fitness to CAR T-cell activity, placing altered immunometabolism among the barriers to effective cellular therapy in this disease^9^. Indeed, when we assessed the mitochondrial content in freshly isolated T and B cells, we observed that the ratio of mitochondrial mass in T versus B cells was much lower in samples from CLL patients than in healthy donors (Figure 2G). This was also associated with a T-cell exhaustion phenotype, as patient T cells exhibited higher expression of exhaustion markers PD-1, LAG-3, and CTLA-4 (Figure 2H).

Altered mitochondrial metabolism may be particularly relevant for chimeric antigen receptor (CAR) T cells, because CAR costimulatory domains impose distinct metabolic programs. CD28-based CAR costimulation favors glycolytic metabolism, whereas 4-1BB-CAR design promotes mitochondrial biogenesis and oxidative metabolism^7,8^. Therefore, we quantified the extent of mitochondrial transfer from three T cell donors modified with either 4-1BB-CAR or CD28-CAR (both targeting CD19). Both the percentage of CLL cells acquiring mitochondria and the amount of transferred mitochondria (i.e. fluorescence intensity) were somewhat higher in cocultures containing 4-1BB-costimulated CAR T cells than in those containing CD28-CAR T cells (Figure 3A, 3B). The same effect was observed using primary CLL cells (Figure 3C), in which cytochalasin B treatment dramatically reduced mitochondrial acquisition by CLL cells and, importantly, decreased PD-1 and CTLA-4 expression on those co-cultured CAR T cells (Figure 3D).

**Figure 3.**
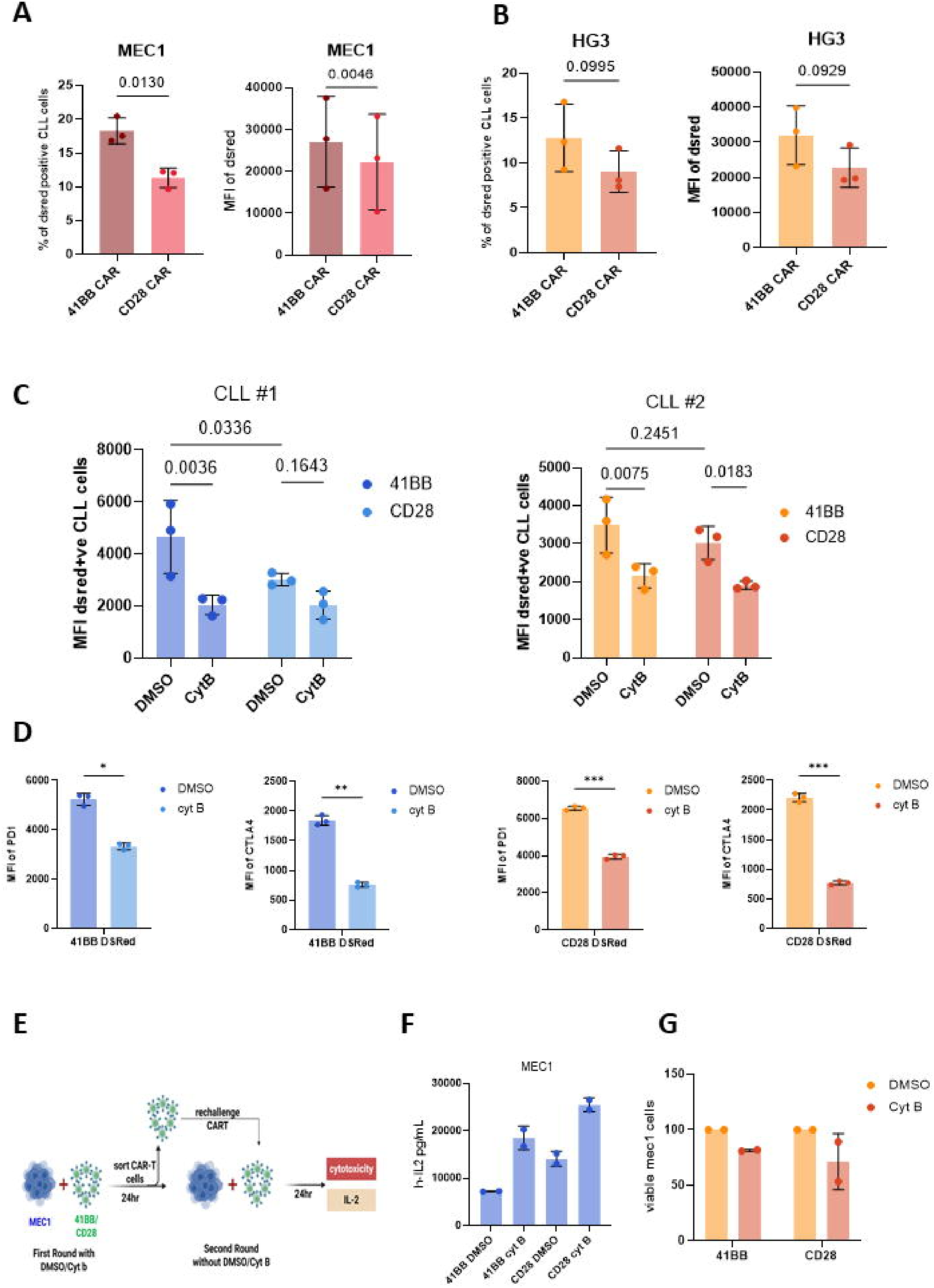
CAR costimulatory architecture–associated differences in mitochondrial acquisition and functional responses to cytochalasin B treatment. **(A, B)** HG3 and MEC1 cells expressing Azurite were cocultured for 24 hours with CD4^+^ CAR T cells expressing mitochondria-targeted dsRed and containing either 4-1BB or CD28 costimulatory domains. Acquisition of CAR T-cell-derived mitochondrial signal by Azurite^+^ leukemic cells was assessed by flow cytometry. Left plots show the percentage of leukemic cells positive for donor-derived mitochondrial signal; right plots show the median fluorescence intensity of the acquired signal. **(C)** Mitochondrial signal acquisition following 24-hour coculture in the presence of DMSO vehicle or cytochalasin B. Cells were stained with an anti-CD3 antibody, and acquisition was assessed in the CD3^−^ leukemic-cell population. **(D)** PD-1 and CTLA-4 expression on CAR T cells following coculture with MEC1 cells at a CAR T-cell:target-cell ratio of 2:1 in the presence of DMSO or cytochalasin B. Cells were stained with antibodies against CD3, PD-1, and CTLA-4 and analyzed by flow cytometry. **(E)** Experimental workflow for the tumor-cell rechallenge assay. **(F)** IL-2 concentrations in coculture supernatants, measured using the Lumit IL-2 assay and quantified against a standard curve. **(G)** Reduction in viable Azurite^+^ target-cell counts in the cytochalasin B group relative to the corresponding DMSO control. In **A–C**, each point represents CAR T cells generated from an individual T-cell donor, with corresponding constructs or treatments derived from the same donor. **F, G** represents two biological replicates.

Finally, we investigated if blocking the transfer can enhance tumor killing properties of CAR-T cells (Figure 3E). CAR-T cells were co-cultured with CLL cells under simultaneous treatment with Cytochalasin B and then sorted out. CAR-T cells recovered from cytochalasin B-treated cocultures exhibited higher tumor-cell killing and greater IL-2 production upon rechallenge than those recovered from DMSO-treated samples (Figure 3F, 3G). In parallel, CellTiter-Glo measurements showed higher ATP levels in viable sorted CAR-T cells from the cytochalasin B groups than in the corresponding DMSO groups for both 4-1BB- and CD28-costimulated constructs (Figure S5). Together, these findings show that reduced mitochondrial deprivation during initial coculture coincided with lower inhibitory-receptor expression, greater subsequent cytotoxic activity, and higher ATP-associated metabolic advantage in recovered CAR-T cells.

In summary, our findings support a model in which CLL cells acquire T-cell-derived mitochondria through contact and actin-dependent intercellular connections called tunneling nanotubes. Mitochondrial acquisition is associated with altered bioenergetics in recipient CLL cells. On the other hand, blocking the mitochondrial transfer results in reduced expression of inhibitory receptors on the surface of donor T cells and improved CAR-T-cell killing activity. The influence of CAR costimulatory architecture on the extent of mitochondrial transfer further points to CAR design as a potential determinant of this interaction. Other studies have shown that mitochondrial transfer from stromal cells to CD8^+^ T cells increases their respiratory capacity, reduces features of dysfunction, and improves antitumor activity^6^. Selectively limiting mitochondrial transfer or preserving CAR-T-cell mitochondrial fitness may therefore represent complementary strategies for improving cellular therapy in CLL.

## Notes

### Competing Interest Statement

The authors have declared no competing interest.

### Funding

- Czech Science Foundation: 22-35273S
- Next generation EU: LX22NPO5102
- Masaryk University: MUNI/A/1733/2025

## REFERENCES

1. Ramsay AG, Johnson AJ, Lee AM, et al. Chronic lymphocytic leukemia T cells show impaired immunological synapse formation that can be reversed with an immunomodulating drug. J Clin Invest. 2008;118(7):2427–2437. doi:10.1172/JCI35017.

2. Riches JC, Davies JK, McClanahan F, et al. T cells from CLL patients exhibit features of T-cell exhaustion but retain capacity for cytokine production. Blood. 2013;121(9):1612–1621. doi:10.1182/blood-2012-09-457531.

3. McClanahan F, Riches JC, Miller S, et al. Mechanisms of PD-L1/PD-1-mediated CD8 T-cell dysfunction in the context of aging-related immune defects in the Eμ-TCL1 CLL mouse model. Blood. 2015;126(2):212–221. doi:10.1182/blood-2015-02-626754.

4. Rustom A, Saffrich R, Markovic I, Walther P, Gerdes HH. Nanotubular highways for intercellular organelle transport. Science. 2004;303(5660):1007–1010. doi:10.1126/science.1093133.

5. Saha T, Dash C, Jayabalan R, et al. Intercellular nanotubes mediate mitochondrial trafficking between cancer and immune cells. Nat Nanotechnol. 2022;17(1):98–106. doi:10.1038/s41565-021-01000-4.

6. Baldwin JG, Heuser-Loy C, Saha T, et al. Intercellular nanotube-mediated mitochondrial transfer enhances T-cell metabolic fitness and antitumor efficacy. Cell. 2024;187(23):6614–6630.e21. doi:10.1016/j.cell.2024.08.029.

7. Kawalekar OU, O’Connor RS, Fraietta JA, et al. Distinct signaling of coreceptors regulates specific metabolism pathways and impacts memory development in CAR T cells. Immunity. 2016;44(2):380–390. doi:10.1016/j.immuni.2016.01.021.

8. Menk AV, Scharping NE, Rivadeneira DB, et al. 4-1BB costimulation induces T-cell mitochondrial function and biogenesis enabling cancer immunotherapeutic responses. J Exp Med. 2018;215(4):1091–1100. doi:10.1084/jem.20171068.

9. Gamal W, Goedhart NB, Simon-Molas H, et al. Mitigating T-cell mitochondrial dysfunction in CLL to augment CAR T-cell therapy: evaluation in an immunocompetent model. Blood Adv. 2025;9(10):2511–2529. doi:10.1182/bloodadvances.2024014822.

