## Supplementary figures and images for "Tumor-Immune cross talk in CLL: Tunneling nanotubes facilitate mitochondrial transfer and are modulated by CAR design"

### Supplemental figures

#### Slide 1
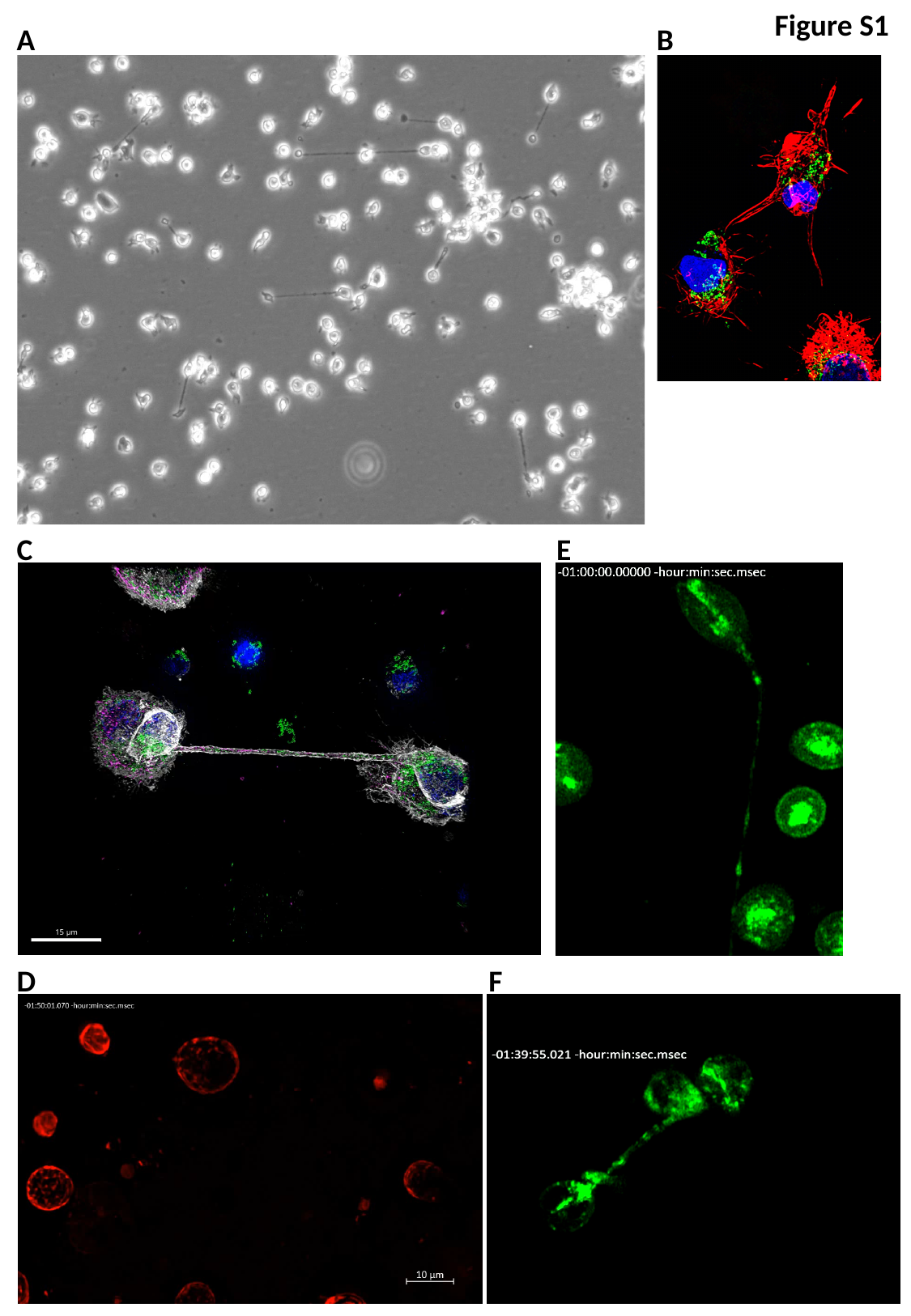

Figure S1
A
B
C
E
D
F

#### Slide 2
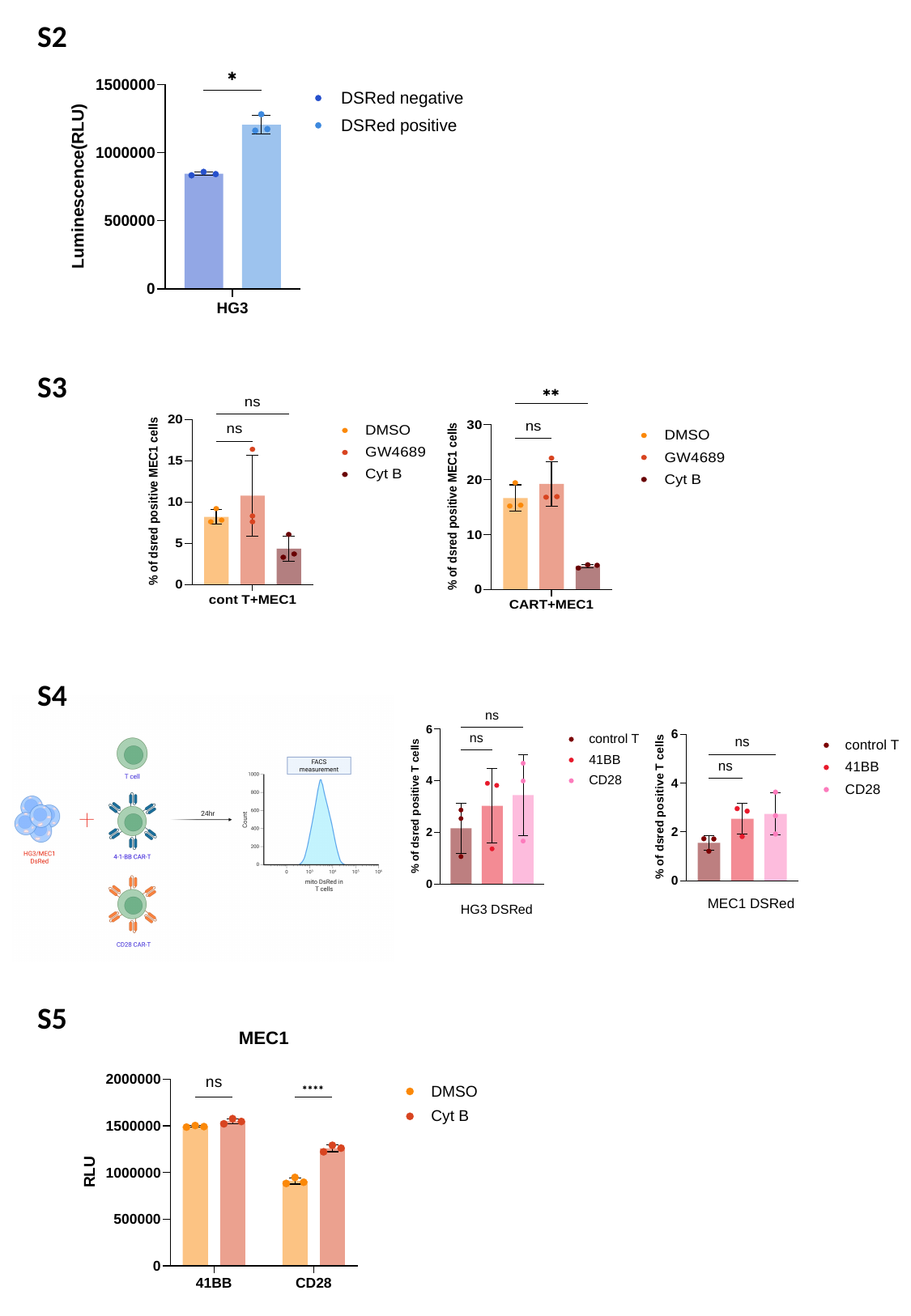

S2
S3
S4
S5
