## Supplementary methods and supplementary figure legends for "Tumor-Immune cross talk in CLL: Tunneling nanotubes facilitate mitochondrial transfer and are modulated by CAR design"

**Supplementary material**

**MATERIAL AND METHODS**

**Cell lines and primary samples**

HG3 and MEC1 CLL cells were transduced with lentiviral particles encoding pLV-Azurite (blue fluorescent protein) to generate stable Azurite-expressing cell lines.

Primary T cells were isolated from healthy-donor buffy coats by Ficoll density-gradient centrifugation and RosetteSep enrichment. Primary CLL samples were selected from the biobank of the Department of Internal Medicine-Hematology and Oncology (University Hospital Brno) and cultured in AIM-V medium supplemented with 10% FBS, 1% penicillin/streptomycin, 100 U/ml IL-2, 100 ng/ml Resiquimod and 50 mM 2-ME. HG3, MEC1 cells were cultured in RPMI medium with 10% FBS and 1% Penicillin/Streptomycin at 37°C and 5% CO_2_.

**CAR T-cell generation**

Lentiviral particles were produced in Lenti-X cells to encode mitochondrially targeted fluorescent DsRed protein, CD19 CARs containing either a 4-1BB or a CD28 costimulatory domain.

Primary T cells were activated for 24 hours with anti-CD3/CD28 beads at a 1:3 bead-to-cell ratio. Activated cells were transduced with concentrated mito-DsRed lentivirus in RetroNectin-coated tubes by centrifugation at 1,500 × *g* for 2 hours at 32°C in the presence of polybrene. After 6 hours, the medium was replaced. The following day, cells were divided into control, 4-1BB CAR, and CD28 CAR groups and transduced with the respective CAR lentiviruses using the same protocol. Cells were expanded in AIM-V medium supplemented with 100 U/ml IL-2

**Coculture and mitochondrial-transfer assays**

Control T cells, 4-1BB CAR T cells, or CD28 CAR T cells were cocultured with HG3, MEC1, or primary CLL cells at a T-cell-to-CLL-cell ratio of 2:1 for the indicated durations. Where indicated, GW4869 or cytochalasin B was added at coculture initiation at a final concentration of 1 μM. Corresponding vehicle-treated cultures served as controls.

At the indicated endpoints, cells were collected, stained with the specified antibodies, and analyzed by flow cytometry. Mitochondrial acquisition was quantified as the percentage of viable Azurite⁺ CLL cells positive for mito-DsRed signal.

**Fixed-cell and live-cell microscopy**

For fixed-cell microscopy, cells were fixed and permeabilized using the fixation/permeabilization Kit and stained with the indicated probes or antibodies. Images were acquired using a Zeiss ELYRA super-resolution microscope and analyzed using Zen and Imaris software. For live-cell imaging, F-actin and mitochondria were labeled with SiR-actin and MitoTracker Deep Red, respectively. Time-lapse microscopy was used to visualize intercellular-connection formation and mitochondrial movement. Technical details of softwares and analysis will be provided upon request.

**Transwell assay**

Mito-dsRed-expressing T cells and CLL cells were cultured in separate compartments of 24-well plates using Transwell inserts with a pore size of 0.4 µm. T cells were seeded in the upper compartment, and CLL cells were seeded in the lower compartment. After 24 hours of coculture, cells were harvested separately from each compartment. Acquisition of T-cell-derived mito-dsRed signal by CLL cells in the lower compartment was assessed by flow cytometry.

**Tumor-cell rechallenge and IL-2 quantification**

CD19-targeting CAR T cells containing either 4-1BB or CD28 costimulatory domains were initially cocultured with MEC1 cells at an effector-to-target (E:T) ratio of (2:1) for 24hr, in the presence of cytochalasin B or DMSO vehicle. Treatments were added at the onset of coculture. Following coculture, viable CAR T cells were isolated by sorting and washed before rechallenge with fresh MEC1 cells in medium without cytochalasin B. Rechallenge assays were performed at same E:T ratio and duration. Following rechallenge, viable Azurite⁺ target cells were quantified by flow cytometry.

Supernatants from the rechallenge co-cultures were collected and stored at −80 °C until analysis. On the day of the assay, samples were thawed, and IL-2 concentrations were measured using the Lumit IL-2 Immunoassay (Promega) according to the manufacturer’s instructions. IL-2 concentrations were calculated using a standard curve.

**Hydrogen peroxide measurement**

Following 24 hours of coculture with mito-dsRed-expressing primary T cells, Azurite⁺dsRed⁺ and Azurite⁺dsRed⁻ MEC1 cells were sorted. Following one hour post-sort recovery period, H₂O₂ was assessed using the ROS-Glo H₂O₂ Assay (Promega) according to the manufacturer’s instructions. Assays were performed using 10,000 cells per well in technical triplicate. Luminescence was measured using a tecan microplate reader.

**Sea horse Real-time ATP production rate assay**

After 24 hours of coculture with primary T cells expressing mito-dsRed, Azurite⁺dsRed⁺ and Azurite⁺dsRed⁻ MEC1 cells were sorted. Cells were allowed to recover for 2 hours before being seeded at 40,000 cells per well in Cell-Tak coated seahorse XFp cell culture miniplates. ATP production rates were assessed using the agilent seahorse XFp analyzer and XFp Real-Time ATP rate assay kit according to the manufacturer’s instructions. Oxygen consumption and extracellular acidification rates were measured before and after sequential injections of oligomycin and rotenone/antimycin A and used to calculate mitochondrial and glycolytic ATP production rates according to the manufacturer’s analysis workflow.

**Flow cytometry**

Cells were washed with PBS and incubated with respective antibodies (**Suppl. Table**) for 30 minutes at 4 °C. After PBS wash, they were resuspended in 300 µL PBS and immediately analyzed on FACSVerse (BD). Data analyses were performed using FlowJo software.

**Statistical analysis**

All statistical analyses were performed using GraphPad Prism version 11.0.2. Data are presented as mean ± standard deviation (SD). For comparisons between two paired groups, statistical significance was determined using paired t-test. For experiments comparing three or more conditions, statistical significance was assessed using one-way analysis of variance (ANOVA), followed by multiple-comparisons testing. A p-value of less than 0.05 was considered statistically significant (*p <0.05, **p <0.01, ***p <0.001, ****p <0.0001).

**SUPPLEMENTARY FIGURE LEGENDS**

**Figure S1. TNT like bridges between CLL cells (A)** HG3 cells were cultured in IBIDI tissue culture flasks and the image was captured in regular phase contrast microscope with 40X objective. **(B)** Fixed and permeabilized IGHV-unmutated CLL cells were imaged by Lattice SIM on a Zeiss Elyra super-resolution microscope equipped with a 63× oil-immersion objective. Nuclei (DAPI, blue), mitochondria (anti-TOMM20 with Alexa Fluor 488 secondary antibody, green), F-actin (phalloidin rhodamine, red). Scale bar 10um.

**Figure S2.** **Acquisition of T-cell-derived mitochondrial signal is associated with altered bioenergetics and in HG3 cells.** ATP content in the sorted leukemic-cell populations, assessed by CellTiter-Glo. Equal numbers of sorted dsred^+^ HG3 and dsred^-^ HG3 cells were used in technical triplicates.

**Figure S3. Effects of cytochalasin B and GW4869 on T-cell-derived mitochondrial signal acquisition by MEC1 cells**. DMSO, Exosome inhibitor (GW4869) and cytochalsin B at 1uM were added at the beginning of the co-culture. Mitodsred acquisition after 24hr was measured using flow cytometer, where dsred positive azurite population was gated to quantify the transfer.

**Figure S4.** **CLL cells donate negligible amount of mitochondria to T/CAR-T cells.** On left, schematic representation of the experiment. HG3 dsred (on middle) and MEC1 dsred (left) cells were co-cultured with control t, 41BB and CD28 CAR-T cells at 2:1 ratio for 24 hrs. Mitodsred acquisition after 24hr was measured using flow cytometer, where azurite negative T cell population was gated to quantify the transfer.

**Figure S5.** **Mitochondrial transfer blockade by Cytochalasin D alters bioenergetics in CAR-T cells.** Both 41BB and CD28 CAR-T cells were co-cultured with MEC1 cells and treated with DMSO and cytochalasin B from the onset of co-culture. Post 24hr co-culture CART cells were sorted and rested for 1hr and ATP content in the sorted CAR-T cell populations were assessed by CellTiter-Glo.
